# Metallo-Supramolecular Helicates and Pillarplexes as Nucleic Acid Binders with Broad Spectrum Antiviral Activities

**DOI:** 10.64898/2026.12.04.771415

**Authors:** Aekkachai Tuekprakhon, Hugo D. Williams, Samuel J. Dettmer, James S. Craig, Aditya Garai, Ross T. Egan, Alexandra A. Heidecker, Alexander Pöthig, Zania Stamataki, Michael J. Hannon

## Abstract

New broad-spectrum antivirals with novel actions are needed to combat viral threats. We explore such new actions through different nano-sized metallo-supramolecular complexes designed to bind structural motifs that are found in the RNA regulatory regions of viruses and retained even as the viral sequence mutates. Three different metallo-supramolecular designs are studied: triple-stranded metallo-cylinders ([M_2_L_3_]^4+^; M= Ni, Ru); an organometallic pillarplex ([Au_8_L’_2_]^4+^); and a quadruple-stranded helicate ([Pt_2_L”_4_]^4+^) drawn from a class of agents variously described as cages or lanterns. All bind to RNA 3-way and 4-way junctions and nucleic acid bulges. Despite their different chemical structures, all three classes dramatically reduce infection by the SARS-CoV-2 virus in Vero cells at 24h, validating our approach of supramolecular design to recognise such RNA motifs. The ruthenium cylinder and gold pillarplex are the most active at 48h, while the nickel cylinder and platinum helicate lose activity at this timepoint highlighting the role of metallo-supramolecular stability. The ruthenium cylinder and gold pillarplex do not affect host cell proliferation, and both retain activity against multiple variants of viral evolution (Ancestral, Alpha, Delta, Omicron BA.1, Omicron BA.2) providing empirical evidence that targeting viral RNA structure can overcome the challenges posed by viral mutation. The gold pillarplex’s reduced efficacy against syncytium-forming variants suggests cell-cell fusion may partially circumvent its antiviral effects. This study highlights viral RNA architecture as an underexploited therapeutic vulnerability and expands the metallo-supramolecular toolbox that can be used for antiviral RNA-structure recognition to organometallic species and new supramolecular shapes and designs, opening up new opportunities.

**Graphical Abstract:** 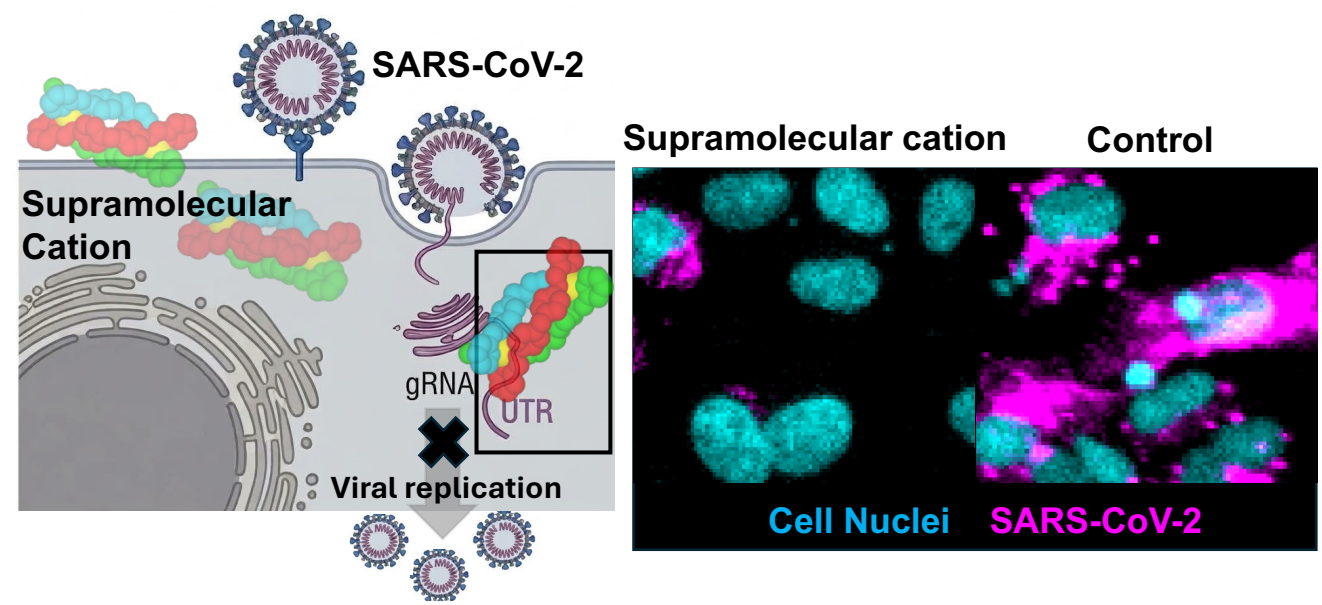

## Introduction

Viruses are a critical threat to humanity, with highly pathogenic outbreaks increasing in frequency. Outbreaks by respiratory viruses (e.g. SARS, 2003; MERS, 2012; SARS-CoV-2, 2019) happen repeatedly and unavoidably [1]. Their airborne or droplet-borne transmission route makes their spread easy and swift, thus increasing the risks of new pandemics. SARS-CoV-2, in particular, disrupted society -the way people live together and interact -across the globe. The prediction of future pandemics by VACCELERATE has listed respiratory viruses, including Influenza and SARS-CoV-2, as the top ranks for the most concerned pandemic-causing pathogens [2]. An additional issue is that high mutation rates of these viruses allow them to escape the immune response and adapt to a broader host and tissue tropism.

The continuing emergence of viral threats underscores the urgent need for fundamentally new antiviral designs against targets that are less vulnerable to viral evolution and capable of supporting broad-spectrum activity against emerging and re-emerging pathogens. Such therapeutics could provide a critical defence against newly emerging viruses before pathogen-specific vaccines become available. Current antivirals most commonly target protein structures especially those with enzymic functions such as proteases and polymerases [3, 4]. Agents that target viral nucleic acid *sequences* or specific viral proteins (such as the spike protein of SARS-CoV-2) are inherently limited in scope both because viral genomes rapidly drift (mutate sequence) to evolve resistant strains and because drug development cannot start before the virus, its nucleic acid and protein sequences are identified.

Metal complexes offer very different chemistries to traditional organic drugs and are deployed in the clinic as anti-cancer drugs (Pt, Ru), photodynamic therapy agents (Pd, Ru) anti-arthritic drugs (Au) antibacterials (Bi) and antimalarials (Fe) [5–11]. Some of these metal complexes were explored as potential antivirals during the Covid-19 pandemic [12–16], with a particular interest paid to Auranofin [17, 18], an anti-arthritic that may also have anti-tumour properties, and to bismuth drugs [19]. Subsequent studies have identified complexes of Ru and Rh [20–23], Au and Ag [24–27], and other metals [28, 29] that have action against SARS-CoV-2. Ru complexes active against Chikungunya Virus, H1N1 Influenza and the HIV virus are also reported [30–34]. In almost all these examples the putative targets have been viral proteins.

Our approach is different and we seek to target viral nucleic acid *structures.* In contrast to sequences, the structures in the untranslated (regulatory) regions (UTRs) in viral RNA are conserved when the virus mutates because they are essential to nucleic acid processing and replication. Without these structures, viruses become replicatively incompetent. Moreover, similar regulatory structures are observed across different families of viruses.

Metal complexes are ideally suited to recognising RNA structures because metals bring cationic charge (increasing the binding to anionic RNA), position organic ligands in 3D allowing a variety of structural spaces to be explored, and are nanoscale in dimensions matching the size-regime of RNA structures and their cavities. Metallo-supramolecular design is particularly powerful [35–40]; we have shown that tetracationic triple-helicate metallo-supramolecular cylinders (Fig. 1a) are an ideal fit for the cavity of a 3-base bulge in the trans-activation response element (TAR) in the UTR of HIV-1, changing its structure and dynamics, and inhibiting HIV replication in cells [41–43]. They also bind bulge and junction structures in the 5’ UTR of SARS-CoV-2 and inhibit the Ancestral strain of SARS-CoV-2 from replicating and prevent subsequent infections in cells [44]. Recent work by Qu that explores a different triple-stranded metallo-supramolecule, that they propose targets an RNA G4 structure (though it also binds bulges) to inhibit SARS-CoV-2, provides further validation of this approach [45, 46].

**Figure 1.**
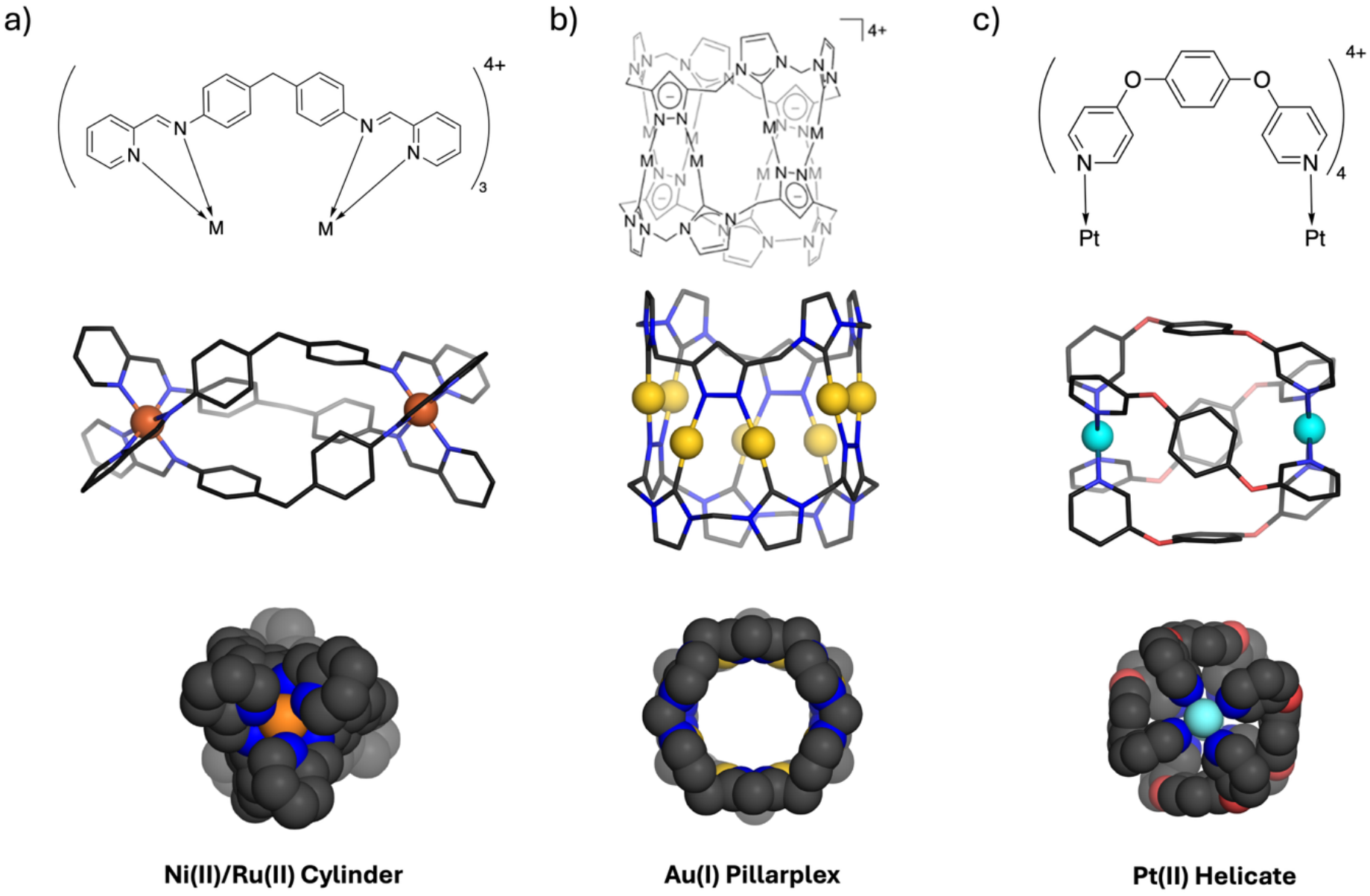
Chemical structures (top), 3D structures (middle), and space-filling representations along the nucleic acid junction-binding axis (bottom) of a) Fe(II)/Ni(II)/Ru(II) cylinder (Fe(II) crystal structure), b) Au(I) pillarplex (crystal structure) [49], and c) Pt(II) helicate (DFT model – and analogous to the Pd crystal structure).

To develop this concept further we now explore the action of supramolecular cylinders against different evolutionary strains of the SARS-CoV-2 virus, and compare them with the action of two other metallo-supramolecular structures – a quadruple-stranded helicate and an organometallic pillarplex -that bind DNA junction structures but have not previously been explored as RNA-binders or antivirals [47, 48].

### Molecular Designs

The compounds investigated in this study are: a Ni(II)/Ru(II) triple-stranded helicate cylinder (Fig. 1a), an organometallic Au(I) pillarplex (Fig. 1b) [49], and a quadruple-stranded Pt(II) helicate (Fig. 1c), which have all previously been shown to bind to non-canonical nucleic acid structures [47, 48, 50–54]. A key feature underpinning the nucleic acid binding properties of these compounds is their outward-facing aromatic surfaces, which facilitate π-stacking interactions with nucleobases. Combined with their 4+ charge, which complements the anionic nature of DNA, and their nanoscale dimensions, these features enable them to target non-duplex DNA structures. Selectivity for particular structures is then governed largely by the size, shape and symmetry of each complex.

The Ni(II)/Ru(II) cylinders (and the Fe(II) analogue) are essentially isostructural and have a trigonal 3D geometry (Fig. 1a) and bind 3WJs with very high affinity (K_d_ ∼ 10^−9^ M) [48]. They also bind to other non-canonical structures such as bulges [55], as well as within the major groove of B-DNA, although with weaker affinity [56–59]. Analogously, the tetragonal symmetry of the Au(I) pillarplex (Fig. 1b) confers selectivity for 4WJs (K_d_ ∼ 10^−7^ M), although it also binds strongly to Y-fork structures and can accommodate 3WJs by opening a base pair to widen the junction cavity [47]. The Pt(II) helicate (Fig. 1c) balances size and shape. Although its four-fold symmetry is compatible with 4WJs, to which it binds only weakly (K_d_ ∼ 10^−6^ M), its relatively small size and flexibility favour 3WJ binding through an induced-fit mechanism (K_d_ ∼ 10^−8^ M) [48].

## Results

### RNA Junctions

We have previously shown that all of these agents bind DNA 3WJs and 4WJs [47, 48, 50], and, with Freisinger, Springler and Sigel, crystallographically characterised the iron(II) cylinder bound in an RNA 3WJ [60]. To explore the RNA-binding of the Au(I) pillarplex and Pt helicate we began by assessing their binding to RNA junctions using polyacrylamide gel electrophoresis (PAGE) with the nickel(II) cylinder as our cylinder control. Both the RNA 3WJ and 4WJ systems used here were stable under the gel conditions in the absence of binders. Binding was therefore primarily indicated by (i) a shift in junction mobility, (ii) a reduction in single-stranded species, consistent with further stabilisation of the assembled junction, and (iii) fluorescent quenching of the SYBR nucleic acid stain (with the extent of quenching dependent on the metallo-compound).

In the 3WJ assay (Fig. 2a), the three RNA oligos form a primary band corresponding to the 3WJ as well as a less prominent, faster-migrating band and a smear, which likely reflect some instability of the junction during electrophoresis. By mixing combinations of the oligos (e.g. only S1+S2), the faster-migrating band is revealed to be a two-stranded structure based on gel shift. With increasing equivalents of Ni(II) cylinder, a slower-migrating band appeared above the 3WJ band, corresponding to a 3WJ–cylinder species. In addition, a reduction in the intensity of non-3WJ bands was observed as the compound drove the equilibrium towards 3WJ. This is similar to previous observations with the Fe(II) analogue [60]. In contrast, addition of the Au(I) pillarplex and Pt(II) helicate led to a slight gel shift, rather than a new band. This was also accompanied by a reduction in the smearing. The Au(I) pillarplex also stabilised an intermediate band, which we attribute to two-stranded Y-fork binding.

**Figure 2.**
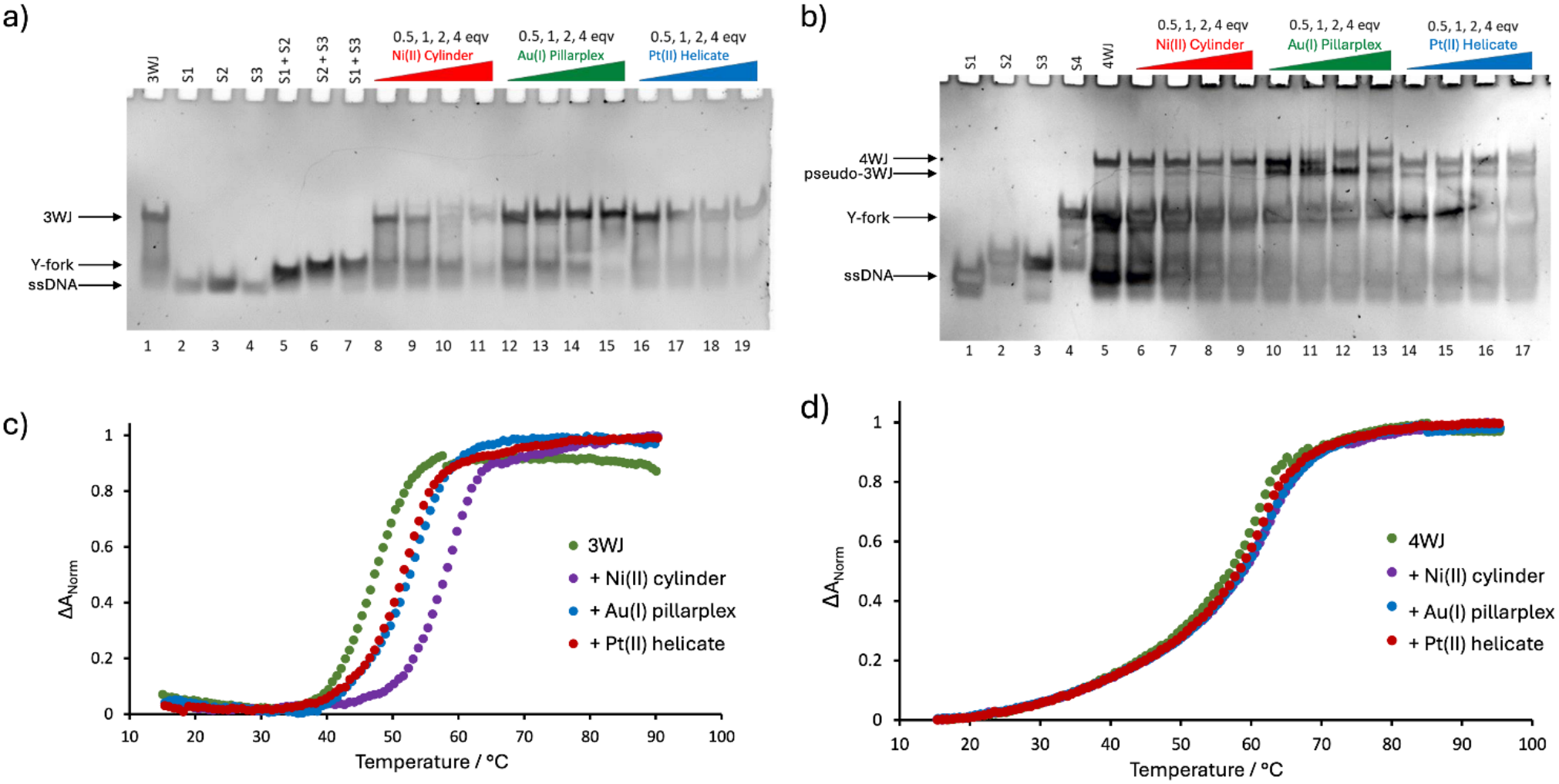
a) PAGE gel of RNA 3WJ (S1+S2+S3; lane 1), combinations of the 3WJ oligos (lanes 2–7) and RNA 3WJ with increasing concentrations (0.5, 1, 2, 4 equiv.) Ni(II) cylinder (lanes 8–11), Au(I) pillarplex (12–15) and Pt(II) helicate (lanes 16–19). b) PAGE gel of ssRNA 4WJ oligos (lanes 1–4), 4WJ (lane 5), and RNA 4WJ with increasing concentrations (0.5, 1, 2, 4 equiv.) Ni(II) cylinder (lanes 6–9), Au(I) pillarplex (lanes 10–13) and Pt(II) helicate (lanes 14–17). c) UV melting curves of RNA 3WJ and d) RNA 4WJ alone (green) and with 1 equivalent Ni(II) cylinder (purple), Au(I) pillarplex (blue) or Pt(II) helicate (red).

An analogous assay was performed with the 4WJ (Fig. 2b). On the gel, the RNA 4WJ oligomers appear as a mixture of one- (single strands with or without intramolecular secondary structure), two- (Y-fork), three- (pseudo-3WJ) and four-stranded (4WJ) structures (Fig. 2b). In the presence of the Ni(II) cylinder, the pseudo-3WJ band became more intense indicating binding to this structure (though the intensity decreased at higher equivalents due to fluorescent quenching of the stain in the presence of the compound), as was seen previously with the DNA 4WJ [47]. A very faint band also appeared above the 4WJ band, which may indicate a small amount of binding to the 4WJ. Increasing concentrations of Au(I) pillarplex gave rise to a strong shift in the 4WJ band, indicating binding to this structure, consistent with previous DNA gels [47]. It also strongly intensified the *pseudo*-3WJ band, which was not seen previously with the DNA 4WJ. This suggests differences in the mode of pillarplex binding to RNA and DNA that enable greater stabilisation of three-stranded RNA structures than their DNA counterparts. The Pt(II) helicate also intensifies the pseudo-3WJ strand, as seen previously for DNA [48], and also induces a small shift in the 4WJ band. Band assignments were aided by gels of all combinations of the four oligos in the presence of 1 equiv. compound (Fig. S1).

Thermal melting experiments (monitoring the absorbance at 260 nm) were used to obtain a measure of the junction stabilisation upon binding. The melting temperature (T_m_) of the RNA 3WJ (Fig. 2c) was recorded as T_m_ = 47.4 ± 0.6 °C. Upon incubation with 1 equivalent of Ni(II) cylinder, the melting temperature increased by 11.3 ± 0.6 °C. With 1 equivalent Au(I) pillarplex or Pt(II) helicate, a smaller increase of 6.0 ± 0.3 °C and 5.0 ± 0.1 °C respectively was observed. Compared to the DNA 3WJ, these increases in T_m_ are modest [48], and may reflect that the RNA 3WJ is inherently more stable than the equivalent DNA 3WJ. The T_m_ of the RNA 4WJ (Fig. 2d) was recorded as 60.4 ± 0.1 °C, and the addition of metal complexes had only a minor effect (ΔT_m_ = 2.0 ± 0.1 °C, 1.7 ± 0.5 °C, and 1.0 ± 0.1 °C for the Ni(II), Au(I) and Pt(II) complexes respectively). Whilst this initially suggests that the compounds have minimal effect on junction stability, it should be noted that the structure(s) to which the measured T_m_ values correspond are unclear, as PAGE indicates that the 4WJ oligonucleotides can form, and the compounds can bind to, a range of structures. Comparisons between different RNA systems is complicated by the different starting T_m_. Work with DNA 3WJs shows that the binding of the cylinders and Pt(II) helicate is driven by a strong enthalpic contribution outweighing an unfavourable entropy term [48].

### DNA Bulges

Bulges, comprising one or more unpaired nucleotides within an otherwise duplex nucleic acid structure, are common structural motifs in viral RNAs, including UTRs [44, 61], and are also found in DNA where they influence local conformation and molecular recognition. We have shown that cylinders bind RNA bulges in the SARS-CoV-2 5ʹ-UTR and the HIV TAR UTR region [41, 42, 44], and, with Malina and Brabec, undertaken a more detailed study of the iron(II) cylinder bulge binding preferences in DNA [55]. For comparison and to understand different bulge size preference we have now investigated the binding of the Au(I) pillarplex and Pt(II) helicate to DNA bulges by PAGE, with nickel(II) cylinder included as a representative cylinder control.

Small, bulged DNAs were designed, made from two strands (S1, S2) with 0–7 unpaired thymine bases (T_0_ unbulged; T_1_-T_7_ bulged) on one strand (S2) comprising the bulge (Fig. 3a). GC base pairs flank each of the bulges to increase the stability of the structure [55]. PAGE was first used to inspect the behaviour of our designed bulge systems (Figs. 3b–c). The T_0_ and T_1_-bulged structures formed a duplex, but the larger bulged structures remained unhybridised in the absence of a binding agent.

**Figure 3.**
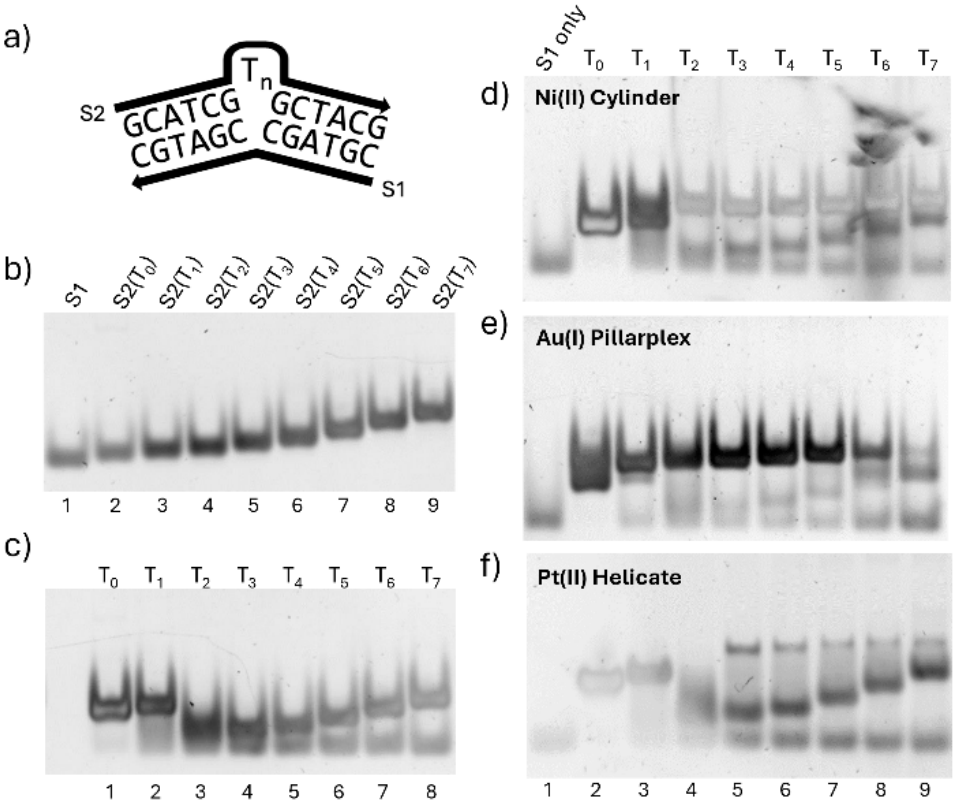
a) Schematic of the bulged DNAs used in this study, where n = 0–7. b) PAGE gel of the individual oligos used in the bulged DNAs, c) PAGE gel of S1 mixed with each S2, d-f) PAGE gels of each bulged DNA mixed with 1 equiv. Ni(II) cylinder (d), Au(I) pillarplex (e), or Pt(II) helicate (f).

The Ni(II) cylinder displayed strong interactions with all the DNA bulges, with new bands forming for all T_2–7_-bulged DNAs, corresponding to the hybridised DNA induced by binding of the cylinder (Fig. 3d). The T_1_-bulged DNA showed a broadening of the band, indicating binding, whilst the T_0_-bulged (i.e. a fully base-paired duplex) DNA did not show a shift or broadening. It is known that the cylinder binds only weakly to double-stranded B-DNA in the grooves [56, 57], so it may be that interaction does not survive during electrophoresis, or it simply doesn’t induce a noticeable gel shift. The Au(I) pillarplex also showed strong interactions with the bulge structures, seen in the formation of strong new bands (Fig. 3e). Interestingly, the interaction appears to be weaker for the larger T_6_ and T_7_ bulged DNAs, despite the greater girth of this compound compared to the Ni(II) cylinder, which does not obviously show this trend. This suggests that the Au(I) pillarplex prefers smaller 3–5 base bulges. The Pt(II) helicate also induces new bands corresponding to DNA–compound species (Fig. 3f) for T_3–7_ bulges, albeit less strongly than the other compounds. The T_2_-bulged DNA structure shows a smeared shift with intermediate gel shift, which may indicate weak binding.

It is clear from these results that the Au(I) pillarplex and Pt(II) helicate are able to bind and stabilise nucleic acid bulge structures *in vitro* as cylinders do.

### Antiviral Action

Having established that the Au(I) pillarplex and Pt(II) helicate bind RNA junctions and nucleic acid bulge structures in the manner of the cylinders, we next explored whether this translates into antiviral activity, and whether the cylinder activity we previously reported against the ancestral strain is retained against the evolutionary variants of SARS-CoV-2 [44].

We applied the same testing protocol as in our previous study [44]. Vero cells were infected with SARS-CoV-2 (MOI = 0.05) in the presence or absence of compound. The virus and compound were added to the cells simultaneously, and cells were fixed at 48 hours post-infection. Infection was quantified by immunofluorescence for viral antigen (using an anti-spike monoclonal antibody) with Hoechst nuclear counterstain, with the frequency of infected cells and total cell numbers enumerated by high content imaging across nine fields of view per condition (Fig. 4). The assay assesses whether cells are infected or not, and so assesses whether the supramolecular agents completely prevent infection of a cell, rather than just reduce the cell’s viral load.

**Figure 4.**
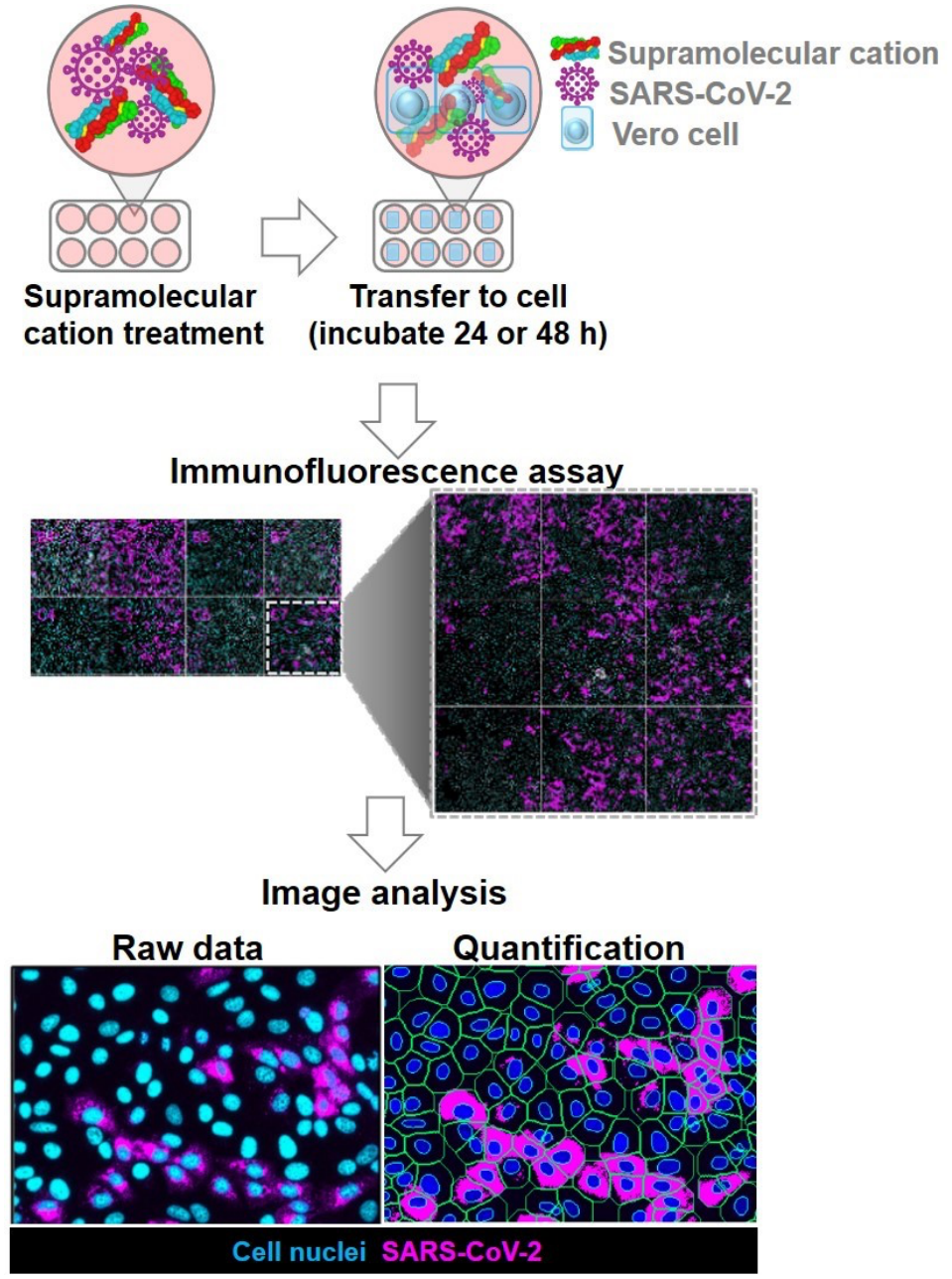
Schematic describing the antiviral assay with immunofluorescence readout for infected cells. Metallo-Supramolecular compounds and SARS-CoV-2 (Ancestral, Alpha, Delta, BA.1 or BA.2) viral particle mixtures were prepared and transferred to Vero cells. After 24 or 48 h post infection, Viral antigen was detected with rabbit anti-spike monoclonal antibody and goat anti-rabbit Alexa 555 (magenta) and cell nuclei were visualised with Hoechst 33342 (cyan). The percentage of antigen-positive cells and total cell numbers were enumerated by high content imaging at [x10] magnification using a CellInsight CX5 high content microscope, sampling nine fields of view per condition.

Alongside the Ru(II) and Ni(II) cylinders used previously, we included the Au(I) pillarplex and the Pt(II) helicate, and extended the panel of viruses from the Ancestral strain to the Alpha, Delta, Omicron BA.1 and BA.2 variants.

The Ru(II) cylinder inhibited infection by every variant tested (Fig. 5a), reducing the frequency of infected cells by 86.88 ± 9.51% (Ancestral), 92.23 ± 6.60% (Alpha), 58.47 ± 25.29% (Delta), 89.21 ± 11.04% (BA.1) and 73.86 ± 38.84% (BA.2), confirming that activity against the ancestral strain is retained as the virus evolves. The Au(I) pillarplex was also active, but its activity was variant-dependent: inhibition was 77.88 ± 11.39% for BA.1 and 63.04 ± 15.15% for BA.2, 54.33 ± 15.60% for Ancestral, was not significant for Alpha (32.40 ± 5.82%), and was absent for Delta. The Ni(II) cylinder and the Pt(II) helicate gave no significant inhibition of any variant at this timepoint (≤5.00% throughout), consistent with the weaker activity of the Ni(II) cylinder relative to its Ru(II) analogue in our earlier work [44]. The differences are apparent in the representative images (Fig. 5b), where viral antigen is largely absent from Ru(II)-treated cultures.

**Figure 5.**
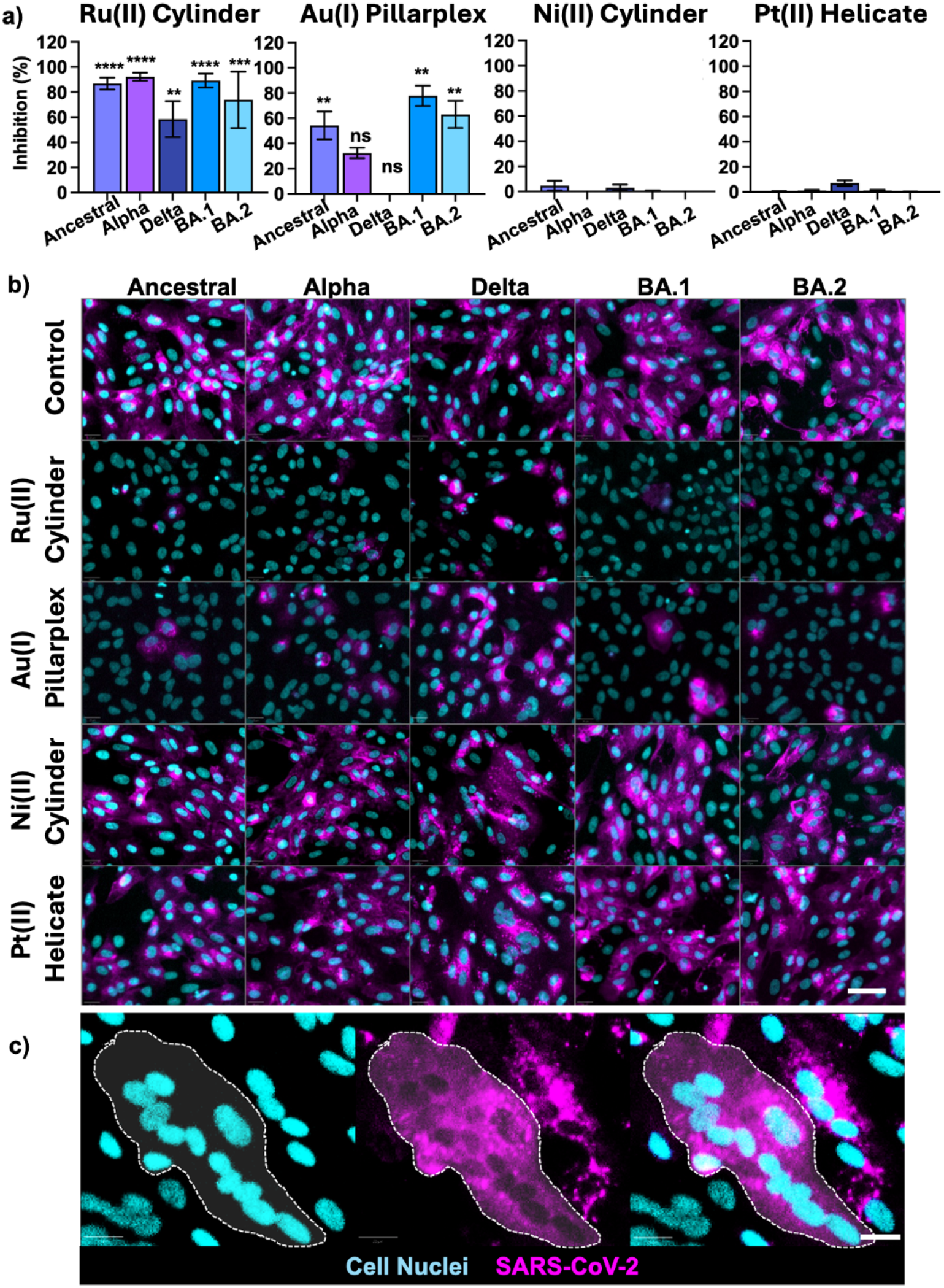
Effect of metallo-supramolecular compounds on infection of Vero cells by SARS-CoV-2 variants at 48 hours. Compounds were used at 75 µM throughout, except for Pt (II) at 50 µM. a) Inhibition of infection by the Ru(II) cylinder, Au(I) pillarplex, Ni(II) cylinder and Pt(II) helicate, expressed as the percentage reduction in antigen-positive cells relative to the vehicle only (DMSO, 1% acetonitrile for Pt) treated infected control. b) Representative immunofluorescence images for each strain and compound, with untreated infected cells as control. Scale bar, 20 µm. c) Syncytium formation in Delta-infected Vero-cells, showing nuclei (left), viral antigen (centre) and the merged image (right), with the syncytium outlined. Scale bar, 20 µm. Data represent the mean of four (two for Pt) independent experiments and error bars show standard deviation. Statistical comparisons are against the vehicle treated infected control by one-way ANOVA with Dunnett’s correction: *p < 0.05, **p < 0.01, ***p < 0.001, ****p < 0.0001, ns, not significant. Significance is not indicated for the Ni(II) cylinder and Pt(II) helicate in panel (a) as no comparison reached significance.

Cell numbers per field were also recorded (Fig. S2). The Ni(II) cylinder and Pt(II) helicate gave modest but significant reductions in cell number relative to the virus-only control over the 48-hour period, indicating small effects on cell proliferation on this timescale. The Ru(II) cylinder and Au(I) pillarplex did not, and in the Delta, BA.1 and BA.2 infections were associated with higher cell numbers than virus alone, as would be expected where infection, and the cell death that accompanies it, has been suppressed.

The variant dependence of the pillarplex activity follows the known fusogenicity of the strains tested. Alpha and Delta, against which the pillarplex was least effective, display markedly enhanced spike-mediated syncytium formation relative to the ancestral strain [62], an effect attributed for Delta to the P681R substitution at the S1/S2 furin cleavage site, which increases spike cleavage efficiency and fusogenicity [63]. Delta also replicates and spreads more efficiently than earlier lineages [64]. By contrast, the Omicron sub-lineages BA.1 and BA.2, against which the pillarplex retained activity, are reported to be attenuated in fusogenicity, using a cell entry route that is less dependent on spike-mediated membrane fusion at the cell surface [65]. Consistent with this, we observed extensive syncytia in Delta-infected cultures, in which multiple nuclei share a common antigen-positive cytoplasm (Fig. 5c).

If these metallo-supramolecular compounds act by binding structural elements within the viral RNA, their effect is expected to depend on the amount of viral nucleic acid present relative to the available compound. Syncytium formation generates a large, shared cytoplasmic compartment supporting extensive viral replication, and the more fusogenic strains accordingly accumulate a far greater burden of viral RNA over a 48-hour infection. At the non-toxic doses used here the compound available is finite, and the reduced apparent activity against Alpha and Delta could be explained by this burden exceeding what the compound can control, rather than by any loss of intrinsic activity against these strains. It is possible that the Ru(II) cylinder may operate via a similar mechanism as the pillarplex, but suppresses higher RNA copy numbers through higher potency or prolonged activity.

To test this, and explore time dependence, we repeated the assay with an earlier, 24-hour endpoint (Fig. 6), a timeframe over which the virus has insufficient time to establish widespread syncytium formation. Under these conditions the Ru(II) cylinder was potently active against every variant, inhibiting infection by 91.96 ± 5.79% (Ancestral), 87.10 ± 17.12% (Alpha), 68.9 ± 18.70% (Delta), 92.30 ± 9.79% (BA.1) and 93.4 ± 5.66% (BA.2) (Fig. 6a), and was now matched in acting against all variants by the Au(I) pillarplex, which inhibited by 97.08 ± 0.98%, 97.4 ± 1.86%, 58.90 ± 29.90%, 94.50 ± 6.91, and 98.3 ± 1.11%, respectively. The Ni(II) cylinder and Pt(II) helicate also showed significant, whilst more modest, inhibition at 24 hours (Ni: 43.99 ± 5.53% Ancestral, 45.96 ± 1.65% BA.2. Pt: 35.63 ± 0.10% Ancestral, 23.17 ± 3.46% BA.2). Cell numbers were unaffected by any compound at this timepoint (Fig. S2), and the near-complete loss of viral antigen from the Ru(II)- and Au(I)-treated wells is clear in the representative images (Fig. 6b). The activity of the pillarplex against Alpha and Delta at 24 hours highlights the time dependence of its antiviral effects. Since less viral RNA will have accumulated at 24h this is consistent with the effect of viral fusogenicity at the later timepoints.

**Figure 6.**
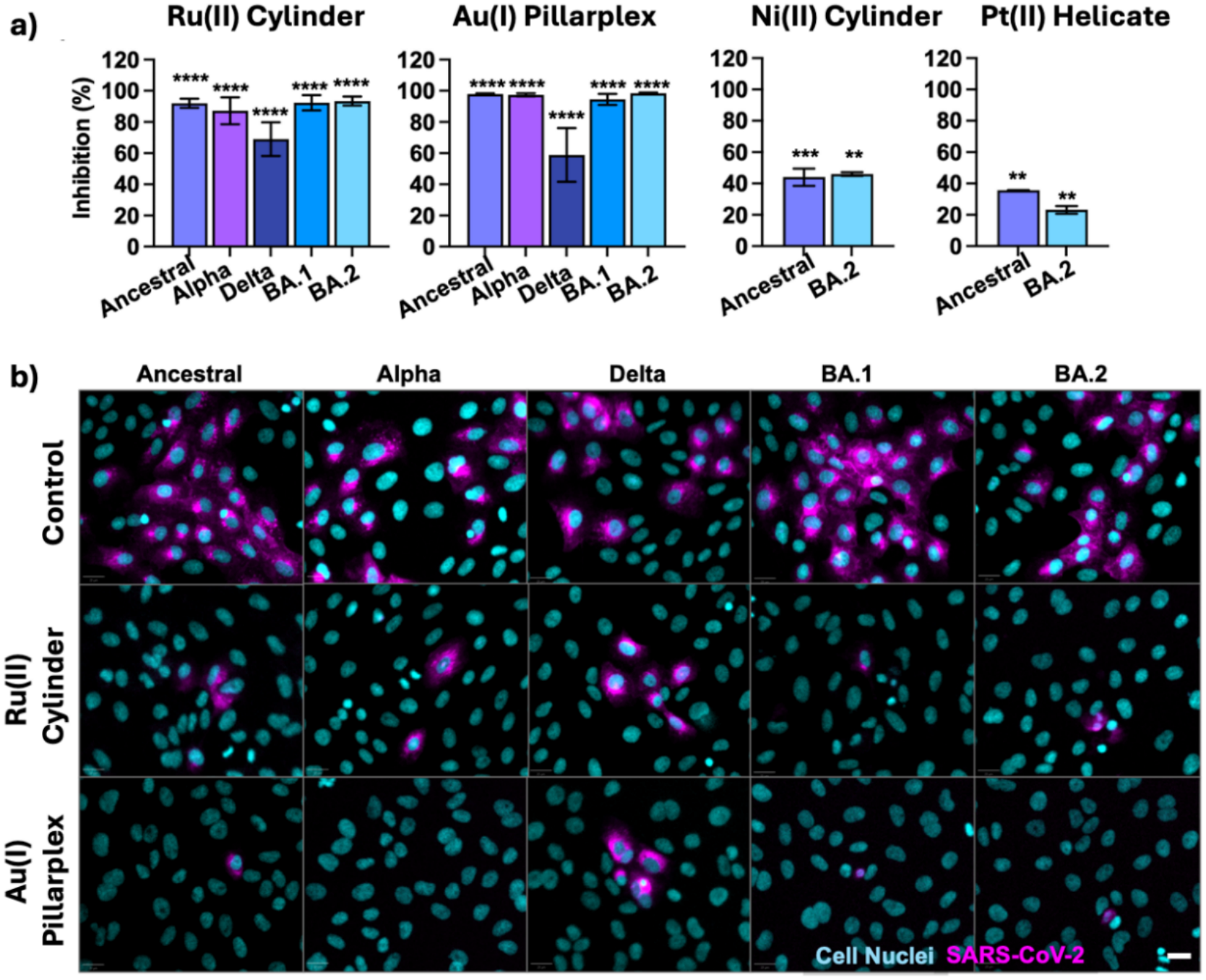
Effect of metallo-supramolecular compounds on infection of Vero cells by SARS-CoV-2 variants at 24 hours. Compounds were used at 75 µM throughout, except for Pt (II) at 50 µM. a) Inhibition of infection by the Ru(II) cylinder, Au(I) pillarplex, Ni(II) cylinder and Pt(II) helicate, expressed as the percentage reduction in antigen-positive cells relative to the vehicle only (DMSO, 1% acetonitrile for Pt) treated infected. b) Representative immunofluorescence images for each strain and compound, with untreated infected cells as control. Scale bar, 20 µm. Data represent the mean of four (two for Pt) independent experiments and error bars show standard deviation. Statistical comparisons are against the vehicle treated infected control by one-way ANOVA with Dunnett’s correction: *p < 0.05, **p < 0.01, ***p < 0.001, ****p < 0.0001.

Taken together, these data show that the Ru(II) cylinder inhibits all five SARS-CoV-2 strains tested, including the Omicron sub-lineages, and that the Au(I) pillarplex is an equally potent inhibitor of the initial infection event (at 24h).

## Discussion

The strains tested herein span the evolution of SARS-CoV-2 from the Ancestral isolate through Alpha and Delta to the Omicron sub-lineages BA.1 and BA.2. These lineages are defined principally by substitution in the spike glycoprotein and they differ substantially in their antigenic and receptor-binding properties. The structured regulatory elements of the 5ʹ UTR, by contrast, are strongly conserved, both across the SARS-related coronaviruses [66] and at the genomic termini of betacoronavirus lineage B isolates more generally [67], as would be expected of elements under functional constraint. On those grounds they have been proposed as resilient antiviral targets [67]. The findings that the Ru(II) cylinder inhibits all five strains with comparable potency, and that the chemically and structurally unrelated Au(I) pillarplex does the same over a 24 hour infection, are consistent with both compounds acting on features of the viral genome that the virus cannot readily alter, rather than on the viral protein surfaces that have driven variant emergence.

Host cells also contain abundant structured RNA, and the possibility that these agents engage host nucleic acid structures alongside viral ones was raised in our earlier work [44]. It is notable that the two most potent antiviral agents did not reduce cell numbers at either 24 or 48h. The antiviral effect reported herein is therefore not a consequence of a general effect on host cell proliferation.

The *in vitro* binding studies demonstrate that all four complexes bind RNA 3WJs, 4WJs and nucleic acid bulges. The differences between their bindings are more subtle with RNA than with DNA; notably the Au(I) pillarplex that prefers DNA 4WJ over 3WJ, stabilised both RNA 4WJ and (*pseudo*)3WJ in the same assay (Fig. 2b). Although there are some differences between the complexes when they encounter the very largest bulges, all bind the smaller bulges most commonly found in viral UTRs.

There are, however, intriguing differences in antiviral activity and its time course, between the different supramolecular cations tested with the Ru(II) cylinder and the Au(I) pillarplex being more efficacious. The Ru(II) and Ni(II) cylinders are structurally analogous, bear the same charge, and (consequently) have the same nucleic acid binding, yet the Ru(II) is more active over a longer time period – indeed the Ni(II) cylinder is essentially inactive at 48h. This reflects the activity trend previously observed with the HIV-1 virus (Ru(II)>Ni(II)>Fe(II) cylinders) [41] and Ancestral strain SARS-CoV-2 [44]. Given that the size/shape/charge and RNA binding of the two cylinders (Ru(II) and Ni(II)) is essentially identical, we surmise that the difference in activity arises from differences in stability. The first row metal is inherently more labile and, although the Ni(II) cylinder is stable for days in buffers in vitro, studies on related Ni(II) cylinders have shown that strong chelator EDTA can scavenge the central metal [68]. The results suggest that the Ni(II) cylinder is slowly degraded inside cells, with the metal scavenged by proteins and other chelators. By contrast, the ruthenium–nitrogen bonds are kinetically and thermodynamically very inert and so the metal cannot readily be removed, leaving the cylinder intact to act against the virus over prolonged periods [69, 70].

While the ruthenium(II) is coordinated by three tris-bidentate ligands, the platinum(II) in the quadruple-stranded helicate is coordinated only through monodentate links and so is potentially a less robust species. Like the Ni(II) cylinder, the Pt(II) helicate shows antiviral activity at 24h but this is lost at 48h. Previous examples of biological studies for [Pt_2_L_4_]^4+^ metallo-supramolecular species (L = bis-pyridyl ligand) are limited [71–73]. The Pt(II) helicate has good stability in solution in vitro [48], and as a class [Pt_2_L_4_]^4+^ cages are more stable than the widely-studied Pd(II) analogues and resistant to competitor nucleophiles/ligands [48, 71, 74]. Uptake of two other [Pt_2_L_4_]^4+^ agents has been explored in zebrafish and cells by following an attached rhodamine [71, 72]. Although the dye does not report on whether the cage is intact, observed differences in uptake with respect to the free ligand indicates at least limited initial stability on bio-relevant timescales. However, studies on a third [Pt_2_L_4_]^4+^ cage noted partial decomposition in the presence of glutathione (t_1/2_ = 38h) [73]. Our observed decline in antiviral activity over time would also be consistent with partial decomposition, highlighting the importance of considering long-term stability when evaluating [Pt₂L₄]⁴⁺ complexes in complex biological environments. Nevertheless these initial results for this new class of Pt(II) quadruple-stranded helicate RNA-structure binders do indicate that, with careful design they may have promise as antivirals.

The Au(I) pillarplex is also a new addition to the suite of supramolecular agents that bind RNA structures and have antiviral action. It is more efficacious than the Pt(II) helicate and retains activity beyond 24h, though its activity profile is lower than the Ru(II) cylinder at 48h. The gold(I) in the organometallic pillarplex is strongly bound to carbenes and to pyrazolate nitrogens, and the macrocylic ligand and multi-metallic structure will enhance the stability of the supramolecule which has been evaluated in vitro [82], though may be less stable than the Ru(II) cylinder in cells and this is consistent with the antiviral activity results. The loss of pillarplex activity against the most fusogenic strains over a 48-hour infection, despite its strong activity at 24 hours, indicates that the effectiveness of these compounds depends on the quantity of viral nucleic acid to be engaged relative to the compound available. This is the expected behaviour of an agent that acts stoichiometrically on a target present in large and growing copy number. It carries the translational implication that such compounds would be expected to perform best when administered early, before viral load has peaked [75], which is consistent with the licensed direct-acting antivirals for COVID-19 having demonstrated benefit when started within a few days of symptom onset [76, 77]. It also suggests that to develop this class we need to optimise the dose–potency relationship, alongside the binding affinity.

Vero cells support efficient SARS-CoV-2 replication and provide a tractable system for comparing compounds across many strains, but they express little TMPRSS2 (Transmembrane Protease, Serine 2) and the virus therefore enters predominantly by the endosomal route rather than by fusion at the plasma membrane [78]. Entry route and fusogenicity are linked, and spike-mediated fusion is more extensive in TMPRSS2-expressing cells, in which the fusogenic phenotype of Delta has principally been characterised [63]. Consistent with this, the attenuated fusogenicity of Omicron has been attributed to its altered usage of TMPRSS2 and its preference for the endosomal route [65, 75]. The variant differences we observe may therefore be underestimated relative to those that would be seen in TMPRSS2-expressing cells.

## Conclusions

The results herein provide strong support for our hypothesis that binding RNA regulatory structures (as opposed to viral proteins/enzymes or RNA *sequences*) is a potent way to create broad-spectrum antivirals that will retain action as the viral sequence mutates. Compounds directed at viral enzymes are vulnerable to escape because the virus tolerates substitution at those sites (indeed resistance pathways for the 3CL protease inhibitor nirmatrelvir have now been defined structurally and functionally [79]). Escape from an agent that recognises a folded RNA element requires the virus to alter a structure on which its own replication depends, and the mutational routes available to it are correspondingly narrow. The retention of activity across multiple variants of viral evolution reported herein is an empirical demonstration of that argument.

The results also validate our approach of using supramolecular design to recognise RNA structures to interfere with viral function. Not only do we show that our previously described supramolecular cylinders are active against different viral mutants, but we demonstrate that two structurally different supramolecular cations (but chosen to have the same core design features of cationic charge and outward facing π surfaces arranged on the nanoscale) can bind the same range of RNA structures, and also have antiviral activities, thereby both substantiating the approach and expanding the classes of supramolecular designs with antiviral action.

The results, however, also yield more detailed nuance, with the importance of stability of the supramolecular compound at different timepoints highlighted for effective action. The Ru(II) cylinder showed the most potent and consistently sustained antiviral activity across the tested variants. The structurally distinct Au(I) pillarplex broadens the architectural scope of this approach and reveals a contrasting, time- and variant-dependent activity profile. The Pt(II) helicate and the Ni(II) cylinder also show activities at early timepoints; these provide a strong base for future iterations of their designs going forwards. Exploring readministration in future studies may offer opportunities to sustain antiviral activity across these supramolecular systems.

The structural motifs targeted here are not unique to SARS-CoV-2. Bulges and junctions of comparable architecture occur in the regulatory regions of unrelated RNA viruses, and the cylinders are known to act on the TAR element of HIV-1 [41]. Agents selected for structural rather than sequence recognition may therefore retain activity across viruses, which is important in the early response to a novel pathogen, and we are actively exploring the potential of this metallo-supramolecular approach to new antivirals.

### Experimental Details

#### DNA/RNA Oligomers

RNA oligomers were purchased from Integrated DNA Technologies (IDT) purified by HPLC, dried, and then used without further purification.

RNA 3WJ S1 = CGGAACGGCACUCG

RNA 3WJ S2 = CGAGUGCAGCGUGG

RNA 3WJ S3 = CCACGCUCGUUCCG

RNA 4WJ S1 = GCCUAGCAUGAUACUGCUACCG

RNA 4WJ S2 = CGGUAGCAGUACCGUUGGUGGC

RNA 4WJ S3 = GCCACCAACGGCGUCAACUGCC

RNA 4WJ S4 = GGCAGUUGACGUCAUGCUAGGC

DNA oligomers were purchased from Sigma Aldrich purified by HPLC, dried, and then used without further purification.

Bulge S1 = CGTAGCCGATGC

Bulge S2 (T_0_) = GCATCGGCTACG

Bulge S2 (T_1_) = GCATCGTGCTACG

Bulge S2 (T_2_) = GCATCGTTGCTACG

Bulge S2 (T_3_) = GCATCGTTTGCTACG

Bulge S2 (T_4_) = GCATCGTTTTGCTACG

Bulge S2 (T_5_) = GCATCGTTTTTGCTACG

Bulge S2 (T_6_) = GCATCGTTTTTTGCTACG

Bulge S2 (T_7_) = GCATCGTTTTTTTGCTACG

#### Metal complexes

Ni(II) cylinder [Ni_2_L_3_]Cl_4_ [80], Ru(II) cylinder [Ru_2_L_3_]Cl_4_ [70], Au(I) pillarplex [Au_8_L’_2_](OAc)_4_ [47, 49], and Pt(II) helicate [Pt_2_L”_4_](NO_3_)_4_ [48], were all prepared as previously described.

#### Biophysical studies

Nanopure^TM^ water was used for all work with DNA and RNA.

#### RNA UV melting

UV melting studies were carried out on a Varian Cary 5000 UV-vis-NIR spectrometer with a sample changer and temperature controller. The stability of the RNA structures with or without metal complexes was determined by monitoring the absorbance at 260 nm (bandwidth, 1 nm, average time 15 s, heating rate 1.0 °C/min, measurement interval 0.5 °C) with increasing temperature. Quartz cuvettes with a 1 cm path length were used for all measurements. For all samples, the RNA was annealed by heating to 95 °C for 5 minutes and allowing to cool slowly before being kept in the fridge until required. Samples were then prepared to a total volume of 1 mL with cacodylate buffer (10 mM cacodylate, NaCl 100 mM, pH 7.4) with an RNA concentration of 1 μM for the RNA 4WJ structure, and 2 μM for the RNA 3WJ. For samples with supramolecular metal complex, an equimolar concentration of the supramolecular metal complex was added to the RNA sample solution (e.g. 1 μM metal complex to 1μM RNA 3WJ for the melting study), and this was considered with respect to the final volume of the prepared samples.

The samples were heated from 15–95 °C and the melting temperature (T_m_) was calculated using the thermal heating programs in-built smoothing function and first derivative calculation (the change in UV absorbance was plotted against the temperature in order to determine when the greatest change in absorbance occurred, this was said to be the T_m_). Each condition was run in triplicate with the reported T_m_ an average of the three individual runs.

#### PAGE Gels

A 15% polyacrylamide gel was prepared by first mixing a solution of 10x TB buffer (5 mL), water (20 mL), and 30% acrylamide/bis-arylamide 37.5:1 solution (25 mL). To this solution ammonium persulfate (10% w/v solution, 400 μL) and TEMED (40 μL) were added simultaneously. The solution was poured between glass plates and was left to set for at least 30 minutes. Before running the gel, the wells were washed out with 1X TB buffer and the gel was pre-run for 10 minutes at 120 V.

Samples were prepared to volume of 30 μL in 1x TBN buffer (Tris base 89 mM, boric acid 89 mM, NaCl 10 mM). Each well contained 1 μM of each oligomer designated for the lane with the appropriate volume of metal complex added from stock solutions. Each sample was incubated at room temperature for 1 hour before a glycerol solution was added to increase the density of the solution (7.5 μL, 75% glycerol). The wells of the gel were then loaded with 12 μL of each sample. The gel was run at 120 V for 2.5 hours.

After running, the gel was immersed buffer supplemented with SYBR Gold nucleic acid stain for 30 minutes before imaging on an Alpha Innotech AlphaImager HP using 302 nm excitation.

#### Antiviral Testing

All work with infectious SARS-CoV-2 was performed in a containment level 3 facility at the University of Birmingham under institutional approval board (Ref: COP-SARS-CoV-2).

The SARS-CoV-2 isolates used were the ancestral strain (England/02/2020), and the Alpha (lineage B.1.1.7), Delta (B.1.617.2), Omicron (B.1.1.529) BA.1 and BA.2 variants. Viral stocks were propagated in Vero E6-TMPRSS2 cells [81] and titrated by plaque assay. A single stock of each virus was used throughout the study.

Vero cells (ATCC CCL-81), derived from African green monkey kidney, were used as host cells for SARS-CoV-2. Cells were maintained in DMEM supplemented with 10% (v/v) foetal bovine serum, 2 mM L-glutamine, 100 U/mL penicillin, [100] µg/mL streptomycin and 1% (v/v) non-essential amino acids, hereafter referred to as culture medium, at 37 °C in a humidified atmosphere containing 5% CO₂.

Antiviral assay. The antiviral assay was performed as described previously^13^ with modifications. Vero cells were seeded into 96-well plates at a density of 1.5 × 10⁴ cells per well and incubated for 18 ± 2 h at 37 °C. Stock solutions of each compound were prepared in vehicle i.e. DMSO (unless specified otherwise) and diluted in culture medium. An equal volume of culture medium containing virus was then added, giving final concentrations of 75 µM compound (except for Pt(II) helicate, 50 µM) and a multiplicity of infection (MOI) of 0.05. The mixture was added to the cells immediately and the cells were incubated for 24 or 48 h at 37 °C in a humidified atmosphere containing 5% CO₂. Control wells received virus with an equivalent volume of vehicle in culture medium in place of compound. After incubation the culture supernatant was removed and the cells were fixed with ice-cold methanol, which also permeabilises the cells, followed by a single wash with phosphate-buffered saline (PBS). Infection was then detected by indirect immunofluorescence.

#### Indirect immunofluorescence assay

Viral antigen was detected using a broad spectrum rabbit IgG monoclonal antibody against the SARS-CoV-2 spike (S1) protein (CR3022, catalogue number mAb12424-100, Native Antigen, United Kingdom), used at 1 µg/mL in PBS containing 2% (v/v) FBS, which also served as the blocking agent. The primary antibody solution (50 µL per well) was added and the plate incubated at room temperature for 1 h, then washed twice with 150 µL per well of PBS. Goat anti-rabbit IgG (H+L) Alexa Fluor 555 conjugate (catalogue number A32732, Invitrogen, Thermo Fisher Scientific) was then added at 1 µg/mL (50 µL per well) and incubated for 1 h at room temperature. Alongside with secondary andtibody, cell nuclei were stained with Hoechst 33342 (catalogue number H3570, Thermo Fisher Scientific) at 0.4 µg/mL in PBS for. The plate was washed twice with PBS before imaging.

#### Imaging and quantification

Plates were imaged on a CellInsight CX5 high content microscope (Thermo Fisher Scientific) at ×10 magnification, analysing nine fields of view per well from triplicate wells. The proportion of infected cells was determined as the percentage of spike-positive nuclei per field. Percentage inhibition was calculated for each compound relative to the vehicle-treated, virus-only control on the same plate. Total nuclei count per field were recorded in parallel as an indicator of compound effects on cell number, which may reflect either compound-related restriction of proliferation or protection from virus-induced cell death depending on the condition.

#### Statistics

Data are presented as mean ± standard deviation from two to four independent experiments, with the number of independent experiments for each condition given in the figure legends. Comparisons were made against the vehicle-treated, virus-only control using one-way ANOVA with Dunnett’s correction for multiple comparisons in GraphPad Prism version 10. Significance is indicated as *p < 0.05, **p < 0.01, ***p < 0.001 and ****p < 0.0001.

## Acknowledgements

This work was funded by the EPSRC Physical Sciences for Health Centre (EP/L016346/1; HDW, JSC, MJH) BBSRC MIBTP (BB/M01116X/1; SJD), an EU Marie Curie Fellowship (H2020-MSCA-IF-2018-844145; AG) and the University of Birmingham (RTE). We thank the Institute of Advanced Study, TU Munich and the Institute of Advanced Studies, U. Birmingham for network meetings to establish the UoB-TUM collaboration. AP was supported by a Vanguard visiting fellowship from the University of Birmingham Institute of Advanced Studies. AT was supported by European Union’s Horizon Europe Research and Innovation Program, under Grant Agreement No. 101058422 (SUPREME) to ZS. ZS was also supported by a Medical Research Foundation intermediate career fellowship MRF-169-0001-F-STAM-C0826 (UK Research and Innovation). MJH was supported by a Leverhulme Trust Research Fellowship (RF-2026-470\4). We thank the University of Birmingham Containment Level 3 facility for support with viral infections. AAH and AP thank the Deutsche Forschungsgemeinschaft (DFG) for funding project No. 434509373 within priority programme 1928 (CoorNets).

## Author Contributions

MJH and ZS conceived, supervised and directed the project. HDW undertook gel and spectroscopic experiments, and designed experiments with MJH. JSC undertook some initial pillarplex gel experiments. SJD, JSC, AG, RTE, AAH and AP designed, synthesised and purified the ligands and metal complexes; SJD prepared stock solutions for virology testing and advised on compound handling. AT and ZS designed and analysed the SARS-CoV-2 virology experiments, which AT undertook supervised by ZS. MJH, SJD, HDW, ZS and AT drafted the manuscript which all authors commented on.

## Supplementary Information

**Figure S1.**
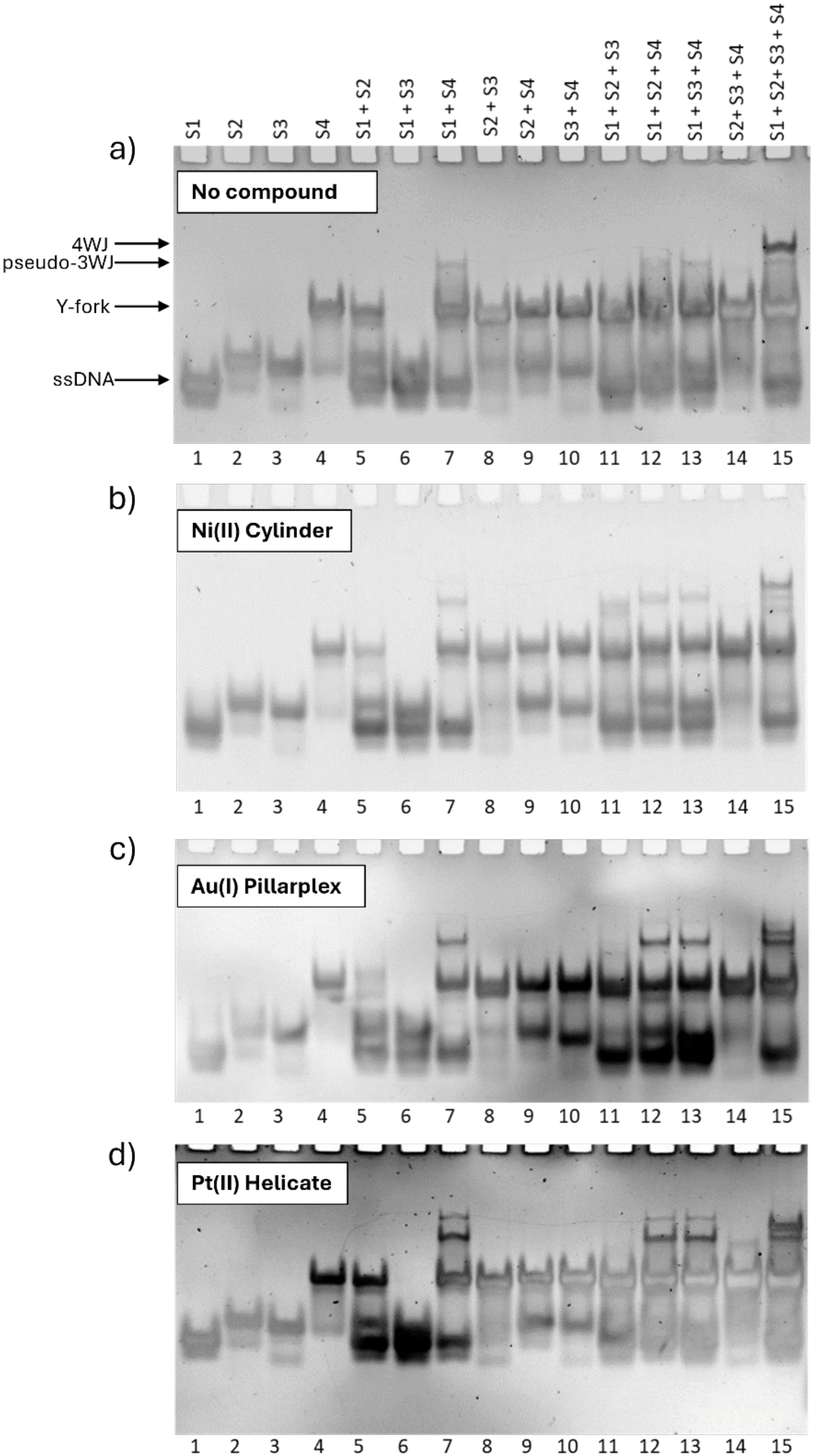
PAGE gels of all combinations of the RNA 4WJ oligos in the presence of a) no compound, b) Ni(II) cylinder, c) Au(I) pillarplex, and d) Pt(II) helicate.

**Figure S2.**
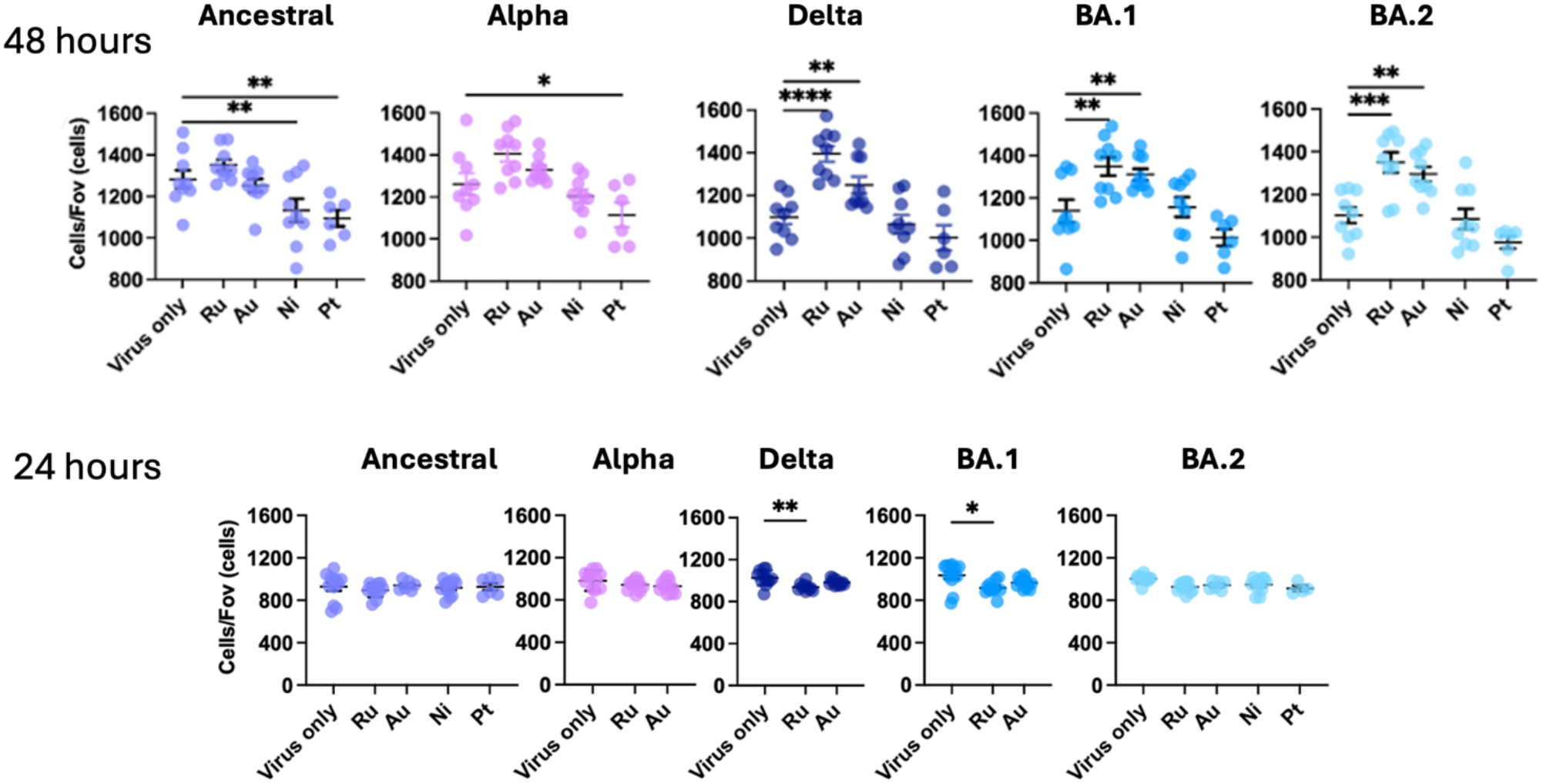
Effect of metallo-supramolecular compounds on Vero cells infected with SARS-CoV-2 variants. Average cell numbers per field of view for each strain, with each point representing one field of view, at 48h (top) and 24h (bottom).

**Figure S3.**
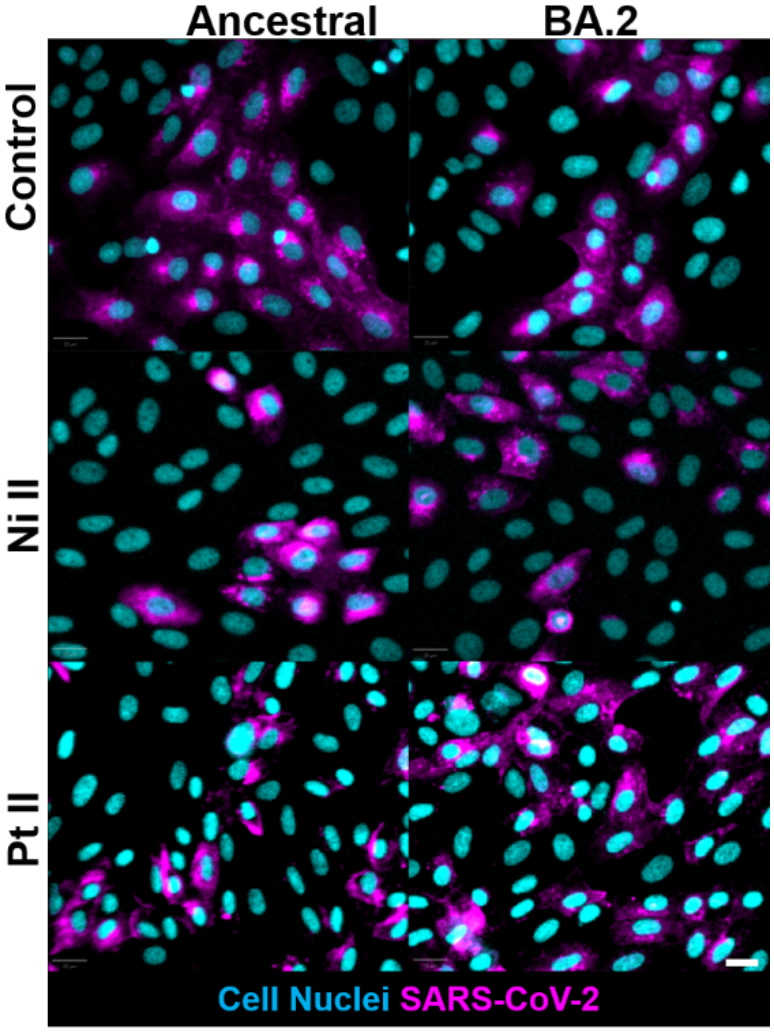
Effect of metallo-supramolecular compounds on infection of Vero cells by SARS-CoV-2 variants at 24 hours. Compounds were used at 75 µM throughout, except for Pt (II) at 50 µM. Representative immunofluorescence images for the ancestral and BA.2 strains treated with the Ni(II) cylinder and Pt(II) helicate compounds, with untreated infected cell controls (same images as in main paper Figure 6) included for clarity. Scale bar, 20 µm.

## Notes

### Competing Interest Statement

The authors have declared no competing interest.

