## Supplementary Figures for "Metallo-Supramolecular Helicates and Pillarplexes as Nucleic Acid Binders with Broad Spectrum Antiviral Activities"

### Supplementary Information Figures

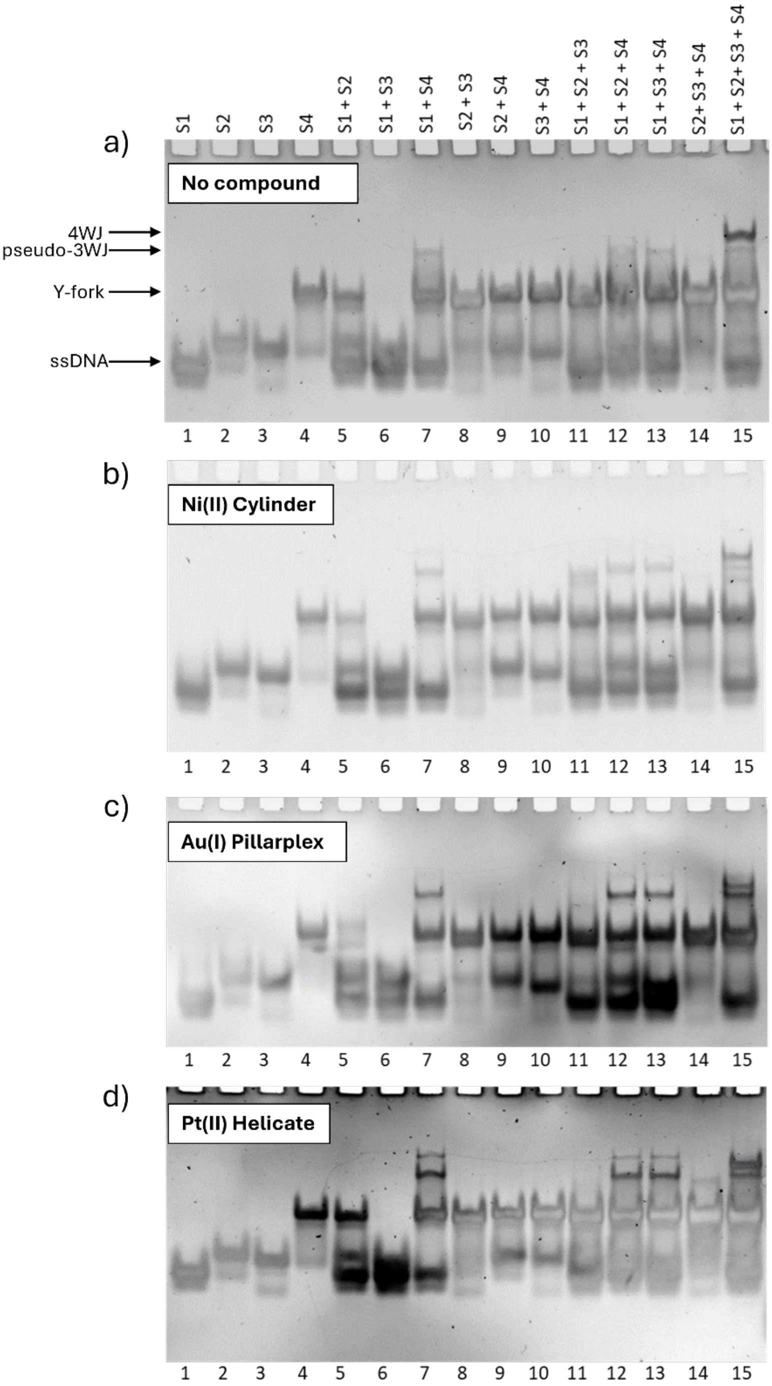


**Figure S1**. PAGE gels of all combinations of the RNA 4WJ oligos in the presence of a) no compound, b) Ni(II) cylinder, c) Au(I) pillarplex, and d) Pt(II) helicate.

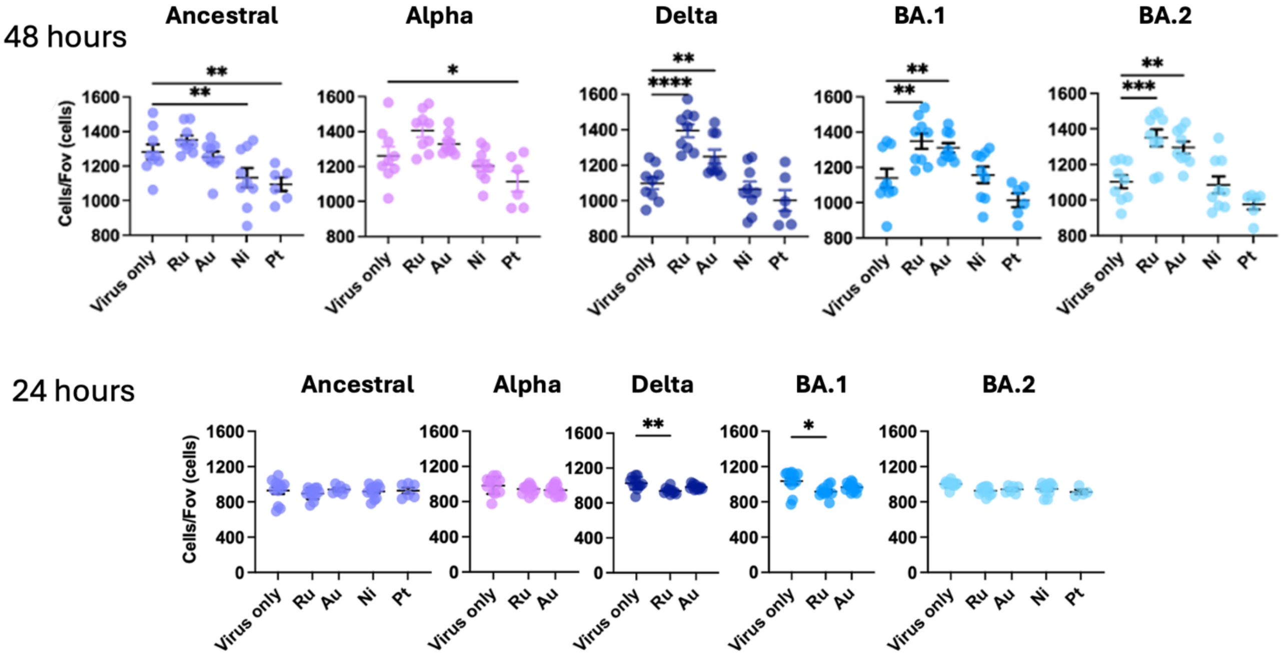



**Figure S2**. Effect of metallo-supramolecular compounds on Vero cells infected with SARS-CoV-2 variants. Average cell numbers per field of view for each strain, with each point representing one field of view, at 48h (top) and 24h (bottom).

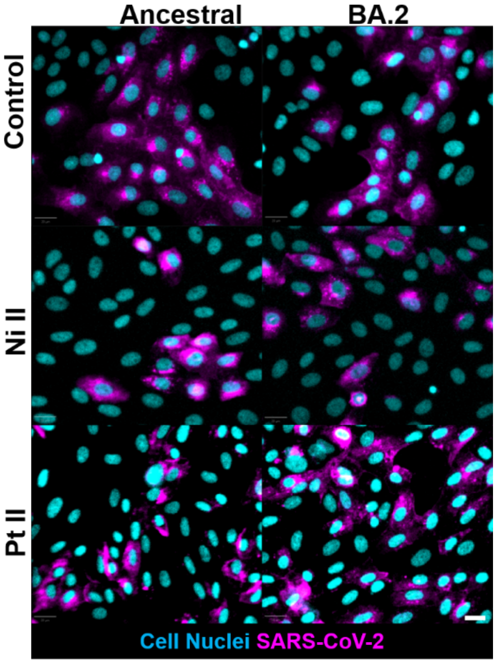



**Figure S3**. Effect of metallo-supramolecular compounds on infection of Vero cells by SARS-CoV-2 variants at 24 hours. Compounds were used at 75 µM throughout, except for Pt (II) at 50 µM. Representative immunofluorescence images for the ancestral and BA.2 strains treated with the Ni(II) cylinder and Pt(II) helicate compounds, with untreated infected cell controls (same images as in main paper Figure 6) included for clarity. Scale bar, 20 µm.
